# Neutrophil JAK2 modulation improves Alzheimer’s disease (AD) outcomes in 3xTg female while worsening outcomes in 3xTg male

**DOI:** 10.64898/2026.12.10.773027

**Authors:** Jacob W. Feldmann, Clara Woods, Farrah McGinnis, Andrew Tiu, Nurullah Sati, Cyrena King, Eelynna Weng, Aminata P. Coulibaly

## Abstract

Neutrophils infiltrate the AD brain, contributing to blood-brain barrier disruption and neuroinflammation. Neutrophil depletion was shown to improve AD pathology. Our lab has recently shown that neutrophils from AD mice have impaired function; a phenomenon observed in neutrophils isolated from AD patients. Recently, we’ve demonstrated that JAK2 activation is important for various neutrophil functions, including migration, activation, and cytokine production. The goal of this study was to determine if the modulation neutrophil activity via JAK2 activation will alter AD progression. Using bone marrow chimeras, we generated a 3xTg mouse with constitutive activation of JAK2 in neutrophils. These mice were longitudinally assessed until 15 months of age using magnetic resonance imaging (MRI), y-maze (for cognitive impairment), and histologically (at endpoint). Under normal conditions, 3xTg females show attrition from 6 months of age with only 15% of mice reaching 15 months. 3xTg mice show attrition from 12 months of age with 70% of mice reaching 15 months. Constitutive neutrophil JAK2 activation reversed this sex-based survival bias leading to better survival in female mice (80% of mice reaching 15 months of age) and early attrition in male mice (starting at 5 months of age and only 40% of mice reaching 15 months of age). MRI analysis showed improved whole brain volume of female 3xTg mice with JAK2 activation. The Y-maze indicated improved spatial memory performance in all 3xTg mice with neutrophil JAK2 activation at 15 months of age. Histological assessment showed increase myelin, axonal and oligodendrocyte density in 3xTg mice with JAK2 activated neutrophils. Further histological characterization showed the presence of neutrophil particles (majority below 100 um^2^). JAK2 activation in neutrophils led to decreased Aβ and increased neutrophil particles in the 3xTg mouse. Morphological characterization showed increased sum of intersection and maximum radius of processes in astrocytes from female 3xTg mice with JAK2 activation in neutrophils. Together, these data show that neutrophils play a complex role in the inflammation associated with AD, with implication to sex differences observed in disease progression.

## Introduction

Alzheimer’s disease (AD) is a progressive neurodegenerative disease characterized by cognitive decline, amyloid-β (Aβ) accumulation, synaptic loss, and widespread neuroinflammation^1^. It most commonly presents in individuals over the age of 65, with incidence rising with advancing age^1^. On average, patients survive 4 to 8 years after diagnosis. Notably, females are disproportionately affected, with a higher lifetime risk and greater neuropathology at death^2–4^. Cognitive decline in AD typically manifests as progressive impairments in memory, executive function, language, and visuospatial abilities^5^. There is mounting evidence that inflammation is a central component of its onset and progression^6^. In the AD brain, neuroinflammation is primarily driven by microglial and astrocytic activation in response to Aβ plaques and neurofibrillary tangles (NFTs). Microglia adopt a pro-inflammatory phenotype, characterized by upregulation of MHC-II, CD68, and secretion of cytokines such as IL-1β, IL-6, TNF-α, and complement proteins^7,8^. Astrocytes become reactive, releasing various cytokines and disrupting glutamate and ion homeostasis^9^. It is postulated that peripheral inflammation contributes to AD pathophysiology, however its contribution to disease etiology is unclear.

Recently, our laboratory characterized the activity and physiology of neutrophils from 2 rodent models of AD, 3xTg and CVN^10^. Our results show that neutrophils from AD mice show impairment in phagocytosis and release of immune modulators in the prodromal stage of the disease. These changes persist in aged mice with AD pathology. Recently, Studies showed that neutrophils isolated from AD patients have impaired phagocytosis and reduced myeloperoxidase activity^11^. Previous studies show that removal of neutrophils from rodent models of AD leads to less pathology and improved cognitive outcomes^12–14^. In this project, we postulate that the detrimental roles associated with neutrophils in AD are due to functional impairment.

In neutrophils, Janus (JAK)/ Signal Transducers And Activators of Transcription (STAT) signaling regulates chemotaxis, cytokine secretion, and NETosis in a context specific manner^15–18^. We recently demonstrated that JAK2 is important for various neutrophil functions, including migration, activation, and cytokine production^19^. To determine if modulating neutrophil activity, through JAK2, would influence AD pathology, chimeric experiments were conducted where neutrophils with JAK2 gain of function mutation were transferred to 3xTg-AD mice early in life (3xTg<JAK2^+nt^). Our data show that modulating JAK2 activity changes the survival sex bias, improved female outcomes, white matter integrity, and astrocyte morphology in the 3xTg-AD model. These data suggest that neutrophil activity is important to AD etiology.

## Material and methods

### Animals

3xTg-AD (or 3xTg) mice (B6;129-Tg(APPSwe,tauP301L)1Lfa Psen1^tm1Mpm^/Mmjax) and 3xTg-WT (or WT) (B6129SF2/J) mice were gifted to us by Dr. Chantler at WVU and subsequently bred in our animal facility (OLAR). Mice were housed under standard conditions, 12:12 hour light/dark cycle, with normal food and water available ad libitum. All procedures were approved by the Institutional Animal Care and Use Committee (IACUC) at West Virginia University.

### Bone Marrow Transplantation (BMT) (Figure 1A)

#### Donor mouse generation

Donor mice were generated by crossing JAK2^+/fl^ (B6N.129S6(SJL)-Jak2^tm1.1Ble^/AmlyJ) with the S100A8-Cre (B6.Cg-Tg(S100A8-cre,-EGFP)1Ilw/J) mouse line, all purchased from JAX. This will generate mice that have constitutively active JAK2 (S100A8-cre x JAK^+/fl^) in neutrophils.

**Figure 1:**
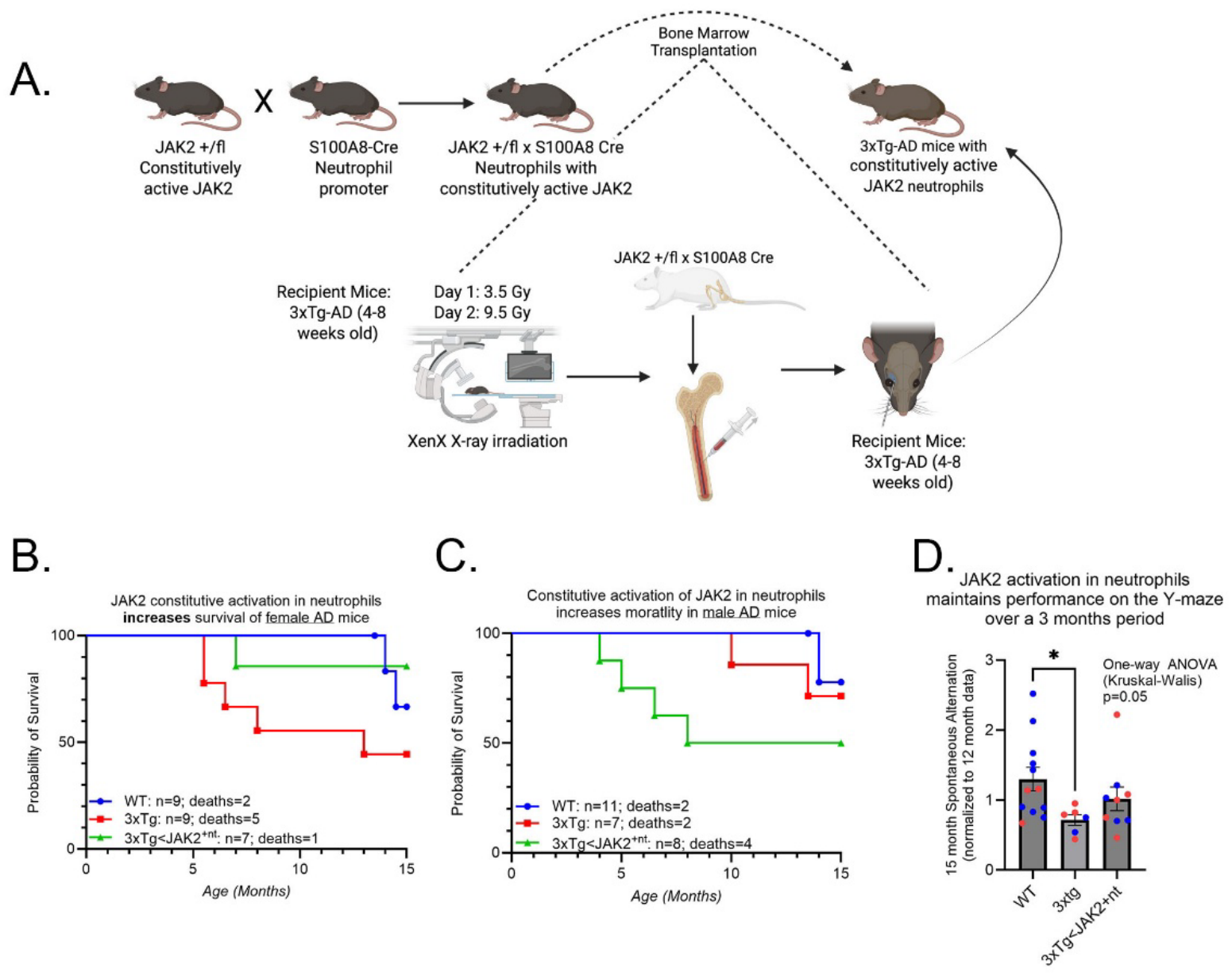
Neutrophil-specific JAK2 modulation differentially impacts survival in 3xTg mice. **A.** Kaplan–Meier survival curves showing the probability of survival across WT, 3xTg, 3xTg<JAK2^+nt^ groups, including both sexes. **B.** Survival curves for male mice: WT, 3xTg-AD, 3xTg<JAK2^+nt^. **C.** Survival curves for female mice: WT (n=9), 3xTg (n=9), 3xTg<JAK2^+nt^ (n=7), and 3xTg<STAT3^-nt^ (n=6). **D.** Performance on the y-maze of WT, 3xTg and 3xTg<jak2^nt^. *p < 0.05. bar graph: means ± SEM

#### Bone marrow collection

Donor mice were overdosed on isoflurane (VetOne, ref#502017) before cervical dislocation. Bone marrow was flushed from the hindlimb bones (tibia and femur) using RPMI (ThermoScientific, ref#11835030 solution with 2mM EDTA (ThermoFisher, ref#15575020). Bone marrow was then filtered through a 70µm strainer (VWR, ref#76327-100), spun at 300G for 5 min, and supernatant discarded. Cell pellets were resuspended in 1mL of RPMI media at 1×10^7^ cells/mL concentration.

#### Chimera generation

At 6 weeks of age, 3xTg mice received full body irradiation in a 2-dose regimen (3.5 grey followed by 9.5 grey separated by a day) using a XenX X-ray irradiator (Xstrahl). After the second irradiation dose, mice received a retroorbital injection of 1×10^6^ bone marrow cells from the respective donor mice. Specifically, 3xTg<JAK2^+nt^ mice were generated after receiving bone marrow cells from S100A8-cre x JAK2^+/fl^. Irradiation control mice were also generated, WT<WT: 3xTg-WT mice were irradiated and received bone marrow from 3xTg-WT mice. 3xTg<WT: 3xTg mice were irradiated and received bone marrow cells from 3xTg-WT mice; 3xTg<3xTg: 3xTg mice were irradiated and received 3xTg-AD bone marrow cells. Of note, bone marrow recipient and donors were sex and aged matched. Mice were left to recover for 6 weeks with Sulfatrim antibiotic water (0.64%; PAIPharma, #00121-0854-16).

### Magnetic resonance imaging (MRI)

Longitudinal in vivo magnetic resonance imaging (MRI) was performed monthly from 4 months to 15 months of age. T1 (220µm)- and T2 (210µm)-weighted images were acquired using Aspect-M7 single tesla coil MRI scanner and aspectimaging software (version: 1.2.0.7). Gadolinium-DTPA (7.5mg/kg; Biopal Ref#MR-00P10) was used as a contrast agent for T1-weighted images, no contrast agent was used for T2. Briefly, mice were anesthetized with 1-2% isoflurane for the duration of imaging. Scout scans were first acquired (sagittal, coronal, and axial), then the ROI box was placed over the head for subsequent T1- and T2-weighted scans. Parameters for T1: TR=500, TE=11.07, TI=100, Horizontal and Vertical FOV=30, number of samples=136, Horizontal and Vertical resolution=0.22, number of slices=14, slice thickness=1mm, number of excitations=5, dwell time=25. Parameters for T2: TR=4050, TE=71.66, TI=100, Horizontal and Vertical FOV=30, number of samples=143, Horizontal and Vertical resolution=0.21, number of slices=14, slice thickness=1mm, number of excitations=5, dwell time=60. For both scans slice orientation was axial, and phase encoding was horizontal. Brain images were collected, and volumetric renderings were generated for each one. Volumetric analyses included measurements of whole brain volume, cortical thickness, and ventricle volume. Image processing and volumetric measurements were performed using VivoQuant software (Version 5.4.1).

### Behavioral assessment

#### Y-maze

The Y-maze task (testing spontaneous alternation) was performed at 12 and 15 months of age to assess spatial working memory. The Y-maze apparatus has a floor that is 5 cm wide, with 3 equal arms (35 cm long with 10 cm walls). Prior to testing, mice were acclimated to the testing room. For testing, mice were placed in arm A of a Y-shaped maze and allowed to explore freely for 5 minutes. Sessions were recorded on AnyMaze software (Version 7.49) with automated tracking to determine total arm entries and spontaneous alterations. An arm entry was defined as 85% of the body in the entry of the arm. Spontaneous alternations (SA- entry into three different arms consecutively) were recorded, and the percentage of alternation was calculated. A successful spontaneous alteration was calculated by 3 consecutive new arm entries and at the end of the 5 minutes the total alterations were divided by the total amount of arm entries, which comes out as a percentage of spontaneous alterations. The SA ratio was used to indicate improvement or decline of spatial working memory, which was determined by dividing the 15-month score by the 12-month score.

### Immunohistochemistry (IHC)

At 16 months of age, mice were transcardially perfused with 1x PBS and then 4% paraformaldehyde (PFA), then brain and meninges were collected for immunohistochemistry. Brain tissues were post-fixed in 4% PFA for at least 1 week, then sectioned sagittally (50µm sections) on a vibratome (Leica VT 1200S). Sections were put into a cryoprotectant (30% sucrose, 30% ethylene glycol, 40% 1x PBS) and stored at −20C until use. Sections of interest were chosen based on morphological details observed in the Allen Brian atlas (Sections used were from plate 4, 5, and 14). Sections were first overnight washed, in PBS, to remove cryoprotectant. The next day, sections were washed, in PBS, 3 times for 5 minutes, and subsequently incubated in blocking buffer (5% NGS and 0.1% Triton-X) for 1 hour. Sections were then stained with primary antibody cocktails containing the following antibodies (1:500 dilution) overnight at 4°C: rabbit anti-Aβ (Cell Signaling, ref#8243), rat anti-Ly6B (neutrophil marker; ThermoFisher, ref#MA5-16541), mouse anti-β3-tubulin- (neuronal marker; Abcam, ref#AB78078), chicken anti-GFAP (astrocyte marker; Thermofisher, ref# PA110004), rabbit anti-Olig2 (oligodendrocyte, Proteintech ref# 13999-1-AP), mouse anti-NF200 (neuron axons; Proteintech, ref#60331-1-Ig),MN1020). Secondary antibodies (ThermoFisher) conjugated against the primary host were added to sections for a 2 hour incubation at room temperature. Sections were mounted on slides and coverslipped with Fluoromount media (ref# 00-4958-02). Images were captured using a Nikon A1R confocal microscope and quantified using IMARIS software (Version 10.2).

#### Image analysis

Confocal z-stacks of the brain were quantified using the IMARIS software. Z-stacks were imported into IMARIS and rendered into 3D volumetric images. For each confocal image, absolute intensity thresholds were adjusted using values obtained from no primary and wild-type controls, to isolate true signals. IMARIS was used to create surface renderings of protein/cells of interest and then the number and their interactions were measured (colocalization and proximity, which is 1µm away or less). Images were also captured using the Olympus VS1200 slide scanner (20x) and images were analyzed on Olympus Olyvia viewer (3.4.1) for area quantification.

For astrocyte characterization, surfaces were created using the “surface” tool for all markers: Ly6B (neutrophils), Aβ, ptau, and GFAP. Ly6B surfaces were binned by volume: nEVs (3 µm^3^ or smaller) and neutrophils (200 µm^3^)^20^. For cell-to-cell interactions and colocalization, the relevant surface was selected and filtered by shortest distance to surface. Distances between neutrophil particles and astrocytes were set to 0 to −0.5 um (phagocytosed/internalized).

#### Sholl and Schoenen Ramification index analysis

Astrocytes in each image were separated into 4 categories: astrocytes (with no detectable internalized protein), astrocytes with internalized Aβ or ptau, astrocytes with internalized nEVs, and astrocytes with both internalized Aβ/ptau and nEVs. Sholl analysis was performed on each cell type. The radius and number of intersections were exported from the statistics tab. Astrocytic morphological characteristics were determined from the information obtained in the Sholl analysis, including Schoenen ramification index (SRI), the sum of intersections, the max radius, and the branch density or “bushiness”, as previously described. These analyses were done in the CA3 region of the hippocampus.

### Statistical Analysis

All data were analyzed using GraphPad Prism software (Dotmatics, San Diego, CA; version 10.4.2). Group differences were assessed using appropriate statistical tests: one- or two-way ANOVA for longitudinal data (MRI, behavioral tasks, histology) with post hoc Tukey’s multiple comparisons test. T-test was used to directly determine comparisons between 3xTg and JAK2 group. If the data did not follow a normal distribution, unpaired non-parametric statistical analysis was performed. Group comparisons were conducted using the Kolmogorov-Smirnov test to evaluate differences in plaque size and neutrophil particle distribution. A p-value<0.05 was considered statistically significant. All datasets were screened for outliers using Grubbs’ test (α=0.05). One female mouse was excluded from the analysis in Figures 6B and 6D based on Grubbs’ test for outliers. Data are presented as mean ± SEM. Kaplan-Meier survival curves were generated for each group and analyzed using the log-rank (Mantel-Cox) test.

## Results

### Neutrophil JAK2 activation improves female survival and decreases male survival in the 3xTg-AD mouse model

In line with previous studies^21^, The 3xTg mouse shows attrition starting at 5.5 months of age, a loss driven by female mice with attrition starting at 7 months of age and 55.5% loss by 15 months (Figure 1B). Male 3xTg mice show attrition from 10 months of age with a total loss of 28.57% at 15 months (Figure 1C). When JAK2 is constitutively activated in neutrophils (3xTg<JAK2^+nt^), the attrition in this group was driven by the male mice with attrition starting at 4 months of age and 55% loss at 15 months (Figure 1C).

Female mice showed very little loss, with attrition starting at 7 months of age with only 14.3% loss at 15 months of age (Figure 1C). Control experiments, for irradiation and bone marrow transplantation, showed no effect on the survival bias present in the 3xTg mice (Supplemental Figure 1), supporting that the changes observed are from the JAK2 activation in neutrophils.

Previous studies showed decreased spontaneous alternation in 3xTg mice with age, reflecting progressive impairment in spatial working memory^22^. In our analysis of cognition, all mice (male and female) that survived to 15 months of age were combined for each group. To assess changes in spontaneous alternation, each mouse’s 15-month score was divided by its 12-month score. A ratio of 1 indicates stable performance, a value below 1 suggests cognitive decline, and a value above 1 implies improvement in spatial working memory. 3xTg-AD mice had a ratio of 0.62, indicating decrease in spatial working memory (Figure 1D), which was significantly lower than the performance of the WT mice. 3xTg<JAK2^+nt^ mice averaged a ratio of ratio of 1, indicating sustained performance on Y maze, which was not different than the performance of the WT mice (Figure 1D). These data suggest that modulating neutrophil JAK2 activity is important to the sex vulnerability and influences cognitive performance in the 3xTg mouse model of AD.

### Constitutively active JAK2 neutrophils promote gradual improvement in brain volume in the female 3xTg mouse

AD pathology includes changes in gross anatomical features^23^, which has been demonstrated in the 3xTg-AD mouse^24^. To determine if the changes observed in survival and cognition are reflected in the gross anatomical structures of the brain, longitudinal magnetic resonance imaging (MRI) was performed on all experimental groups. 3xTg mice showed decreased whole brain volume, and increased ventricle size in both male and female mice when compared to WT controls across time (Figure 2A-C). In the 3xTg<JAK2^+nt^ mice, female mice showed improved whole brain volume starting at 6 months of age (Figure 2A), with no effect on cortical thickness or ventricle size (Figure 2B-C).

**Figure 2:**
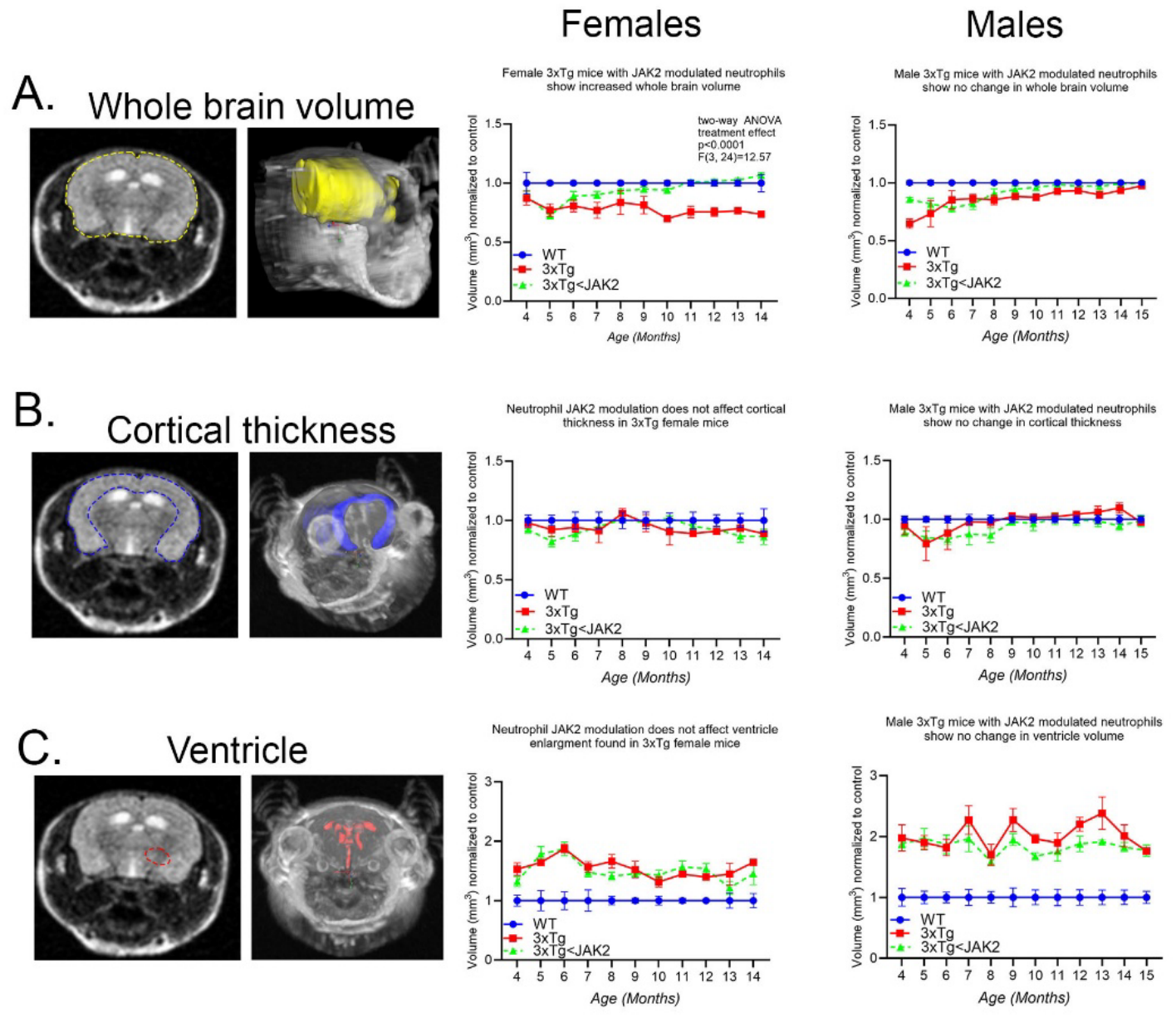
Neutrophil JAK2 modulation improves whole brain volume without affecting cortical thickness or ventricle volume in female mice. **A.** Representative MRI and 3D reconstruction of whole brain volume. Longitudinal analysis of whole brain volume from 4 to 15 months (sex stratified) shows increased volume in female 3xTg<JAK2^+nt^ mice (n=10* −12 mice), with no change in male mice (4*-8). WT mice (female: n=11*-20; male: n= 4* −9) serve as the reference group. **B.** Longitudinal analysis in females: 3xTg<STAT3^-nt^ (n=6-3), 3xTg<JAK2^+nt^ (n=7-4), 3xTg-AD (n=6-2), WT (n=9-4). **B.** Representative MRI images used for cortical thickness measurements in females and males. **C.** Representative MRI images used for ventricle volume measurements in females and males. All data were normalized to WT control values. *p < 0.05. Points represent group means ± SEM.

### JAK2 activation in neutrophils shows improved myelination in aged 3xTg mice

Longitudinal MRI analysis revealed that neutrophil-specific modulation of JAK2 signaling influences whole brain volume in female 3xTg mice without significantly affecting cortical thickness or ventricle size. We assessed white matter tracts in these brain, indeed white matter degeneration is a prominent feature of AD^25^. In this study, we focused on 3 white matter tracts: the stria terminalis (ST), the fimbria, and the internal capsule (IC). These tracts are highly vulnerable to degeneration in both human patients^26^ and mouse models^27^. The 3xTg mouse shows significant reduction in myelin density in all three regions when compared to WT controls (Figure 3). JAK2 activation in neutrophils led to increased myelin density in all three regions at 15 months of age (Figure 3).

**Figure 3:**
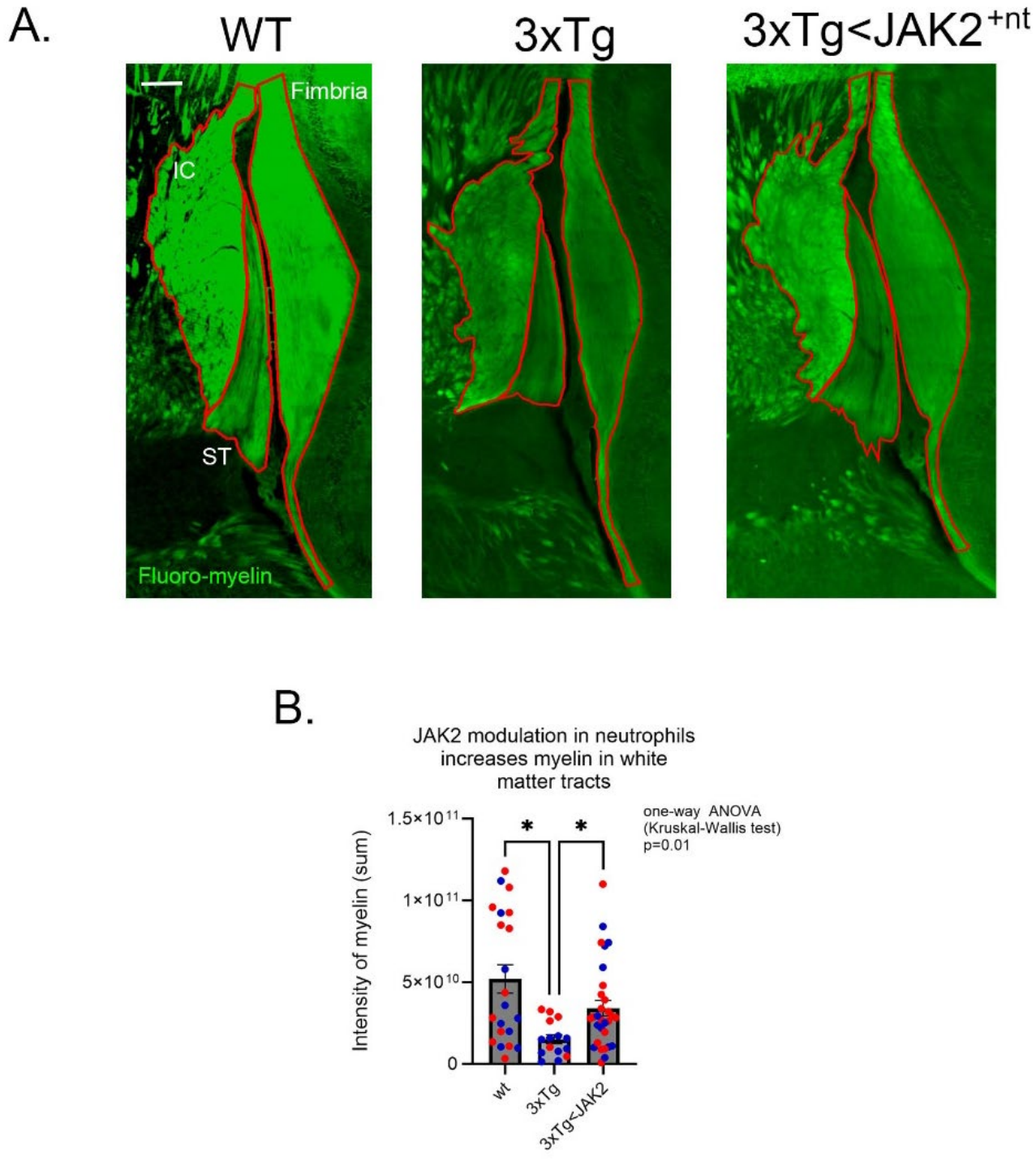
Neutrophil JAK2 modulation improves myelin in white matter tracts of the 3xTg mouse. **A.** Representative micrographs from sagittal brain sections stained with fluoro-myelin. **B.** Graphic representation of myelin intensity in the fimbria at 15 months of age. Data represent group means ± SEM, with individual data points shown by sex (males= blue, females= pink). *p < 0.05. Scale bar= 100µm.

### JAK2 activation improves myelin density in the 3xTg mouse by improving myelin density and oligodendrocyte lineage cells

Loss of myelinated axons, and reductions in oligodendrocyte lineage cells (Olig2) are hallmarks of disrupted white matter integrity in both human and mouse AD models. Therefore, we assessed the density of axons and oligodendrocytes by quantifying neurofilament (NF200+) and oligodendroglia (Olig2+) in the fimbria at 15 months of age (Figure 4A). 3xTg-AD mice show a significant reduction in neurofilament relative to WT controls (Figure 4B). The 3xTg<JAK2^+nt^ showed an increase neurofilament compared to the 3xTg-AD mice, which was not significantly different from WT controls (Figure 4B). 3xTg-AD mice show a significant decrease in oligodendroglia (Figure 4C), a decrease that is remedied in 3xTg<JAK2^+nt^ mice (Figure 4C). Characterization of neutrophils in the 3xTg brain parenchyma shows the presence of small particles that are also Ly6B. Most of these particles had an area less than 100 µm^2^ (Supplemental figure 2). This size includes all extracellular vesicles that have been described in neutrophils (from migrasomes to cytoplasts)^28^. Characterization of the 3xTg brain showed increased association between neutrophil particles and neurofilaments (Figure 4D)/ oligodendroglia (Figure 4E) in the 3xTg<JAK2^+nt^ mouse.

**Figure 4:**
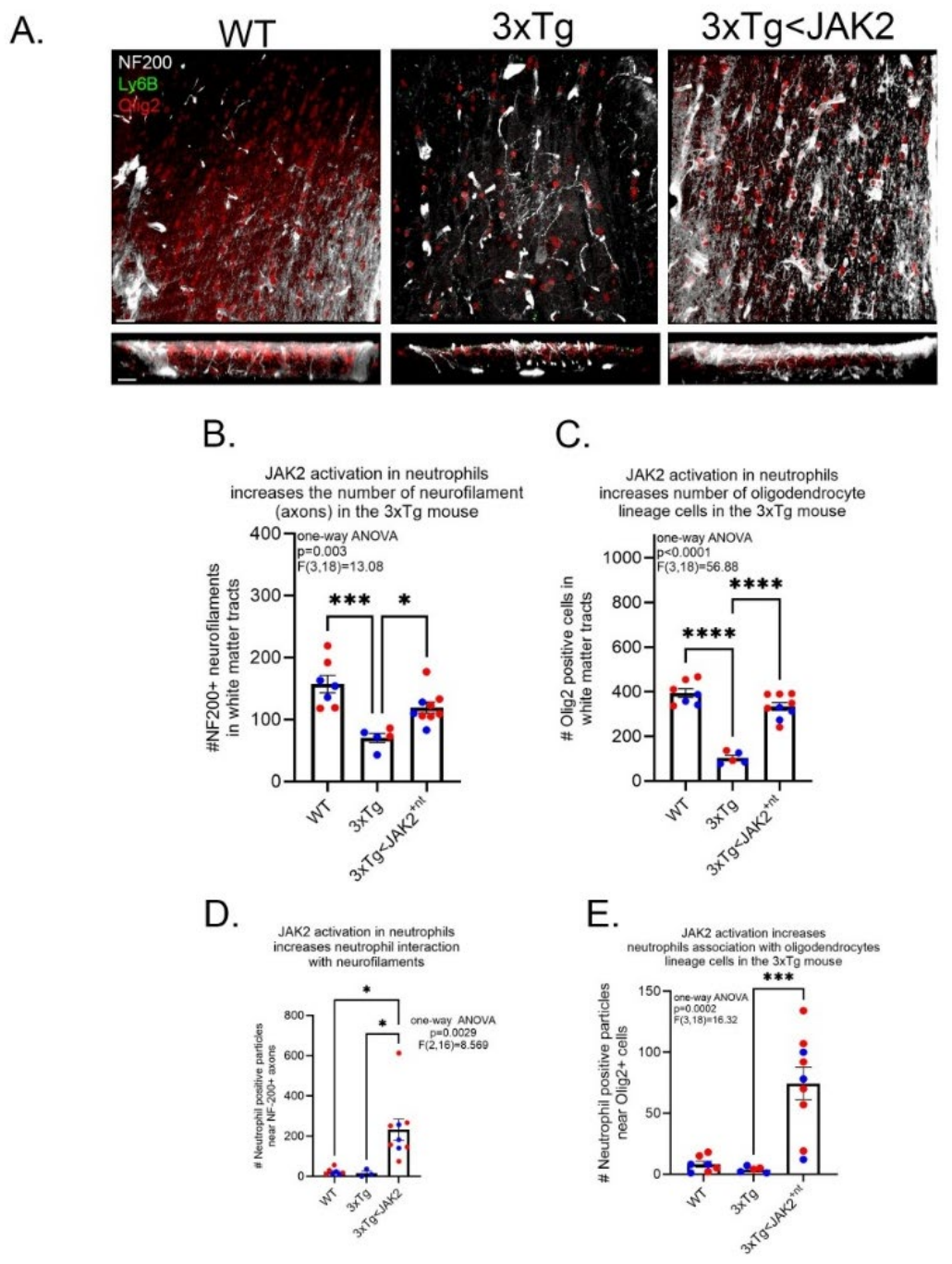
Neutrophil JAK2 modulation improves axon and density of oligodendroglia in the fimbria. **A.** Representative confocal micrographs of WT, 3xTg, 3xTg<JAK2^+nt^, stained for axons (NF200), oligodendroglia (Olig2), and neutrophils (green, Ly6B) in the fimbria. **B.** Quantification of NF200-positive axons in the WT, 3xTg, and 3xTg<JAK2^+nt^. **C.** Quantification of Olig2-positive oligodendroglia in the WT, 3xTg, 3xTg<JAK2^+nt^. **D.** Quantification of neutrophils associating with NF-200 axons in the fimbria of the WT, 3xTg, and 3xTg<JAK2^+nt^. **E.** Quantification of neutrophil association with Olig2-positive cells in WT, 3xTg, and 3xTg<JAK2^+nt^. Data represent group means ± SEM. Individual data points shown by sex (males= blue, females= pink). *p < 0.05. Scale bar= 20µm.

### Astrocyte phagocytosis of neutrophil-tagged Aβ increases over time and is reduced by constitutively active JAK2 neutrophils in the lateral hypothalamus (LHA)

Neutrophils extracellular vesicles are immunomodulatory. They are shown to act as trail for immune cells, induce proinflammatory response, and dampens inflammation based on the context^29–32^. Astrocyte’s role in the neuroinflammation observed in AD is well documented^33–36^. Therefore, we characterized the association of astrocytes with nEVs, Aβ and hyperphosphorylated tau (p-tau) in the 3xTg mouse. This characterization was focused on the hypothalamus, due to the changes observed in the survival of the 3xTg<JAK2^+nt^ mouse.

Characterization of 15 months old mice showed no difference in the number of astrocytes found in the hypothalamus of the WT, 3xTg, and 3xTg<JAK2^+nt^ (Figure 5A). Interestingly, 15 months old 3xTg<JAK2^+nt^ mice showed a decrease in Aβ density and increased density in neutrophil particles (Figure 5A), with no difference in p-tau and the association of neutrophil particles with Aβ or p-tau (Supplemental figure 2), when compared to 3xTg mouse. Astrocytes were readily observed with internalized proteins in the 3xTg mouse (Figure 5B). There were no differences in the number of astrocytes with internalized Aβ or neutrophil particles between 3xTg and 3xTg<JAK2^+nt^ mice (Figure 5B). On the other hand, there was a significant decrease in the number of astrocytes with internalized p-tau in the 3xTg<JAK2^+nt^ (Supplemental figure 2). There was no difference in the number of astrocytes with both proteins in 3xTg<JAK2^+nt^ mice. Proportional characterization shows that the constitutive activation of JAK2 in neutrophils led to less astrocytes with internalized Aβ, and more cells with p-tau, in both male and female mice at 15 months of age (Supplemental figure 2D).

**Figure 5:**
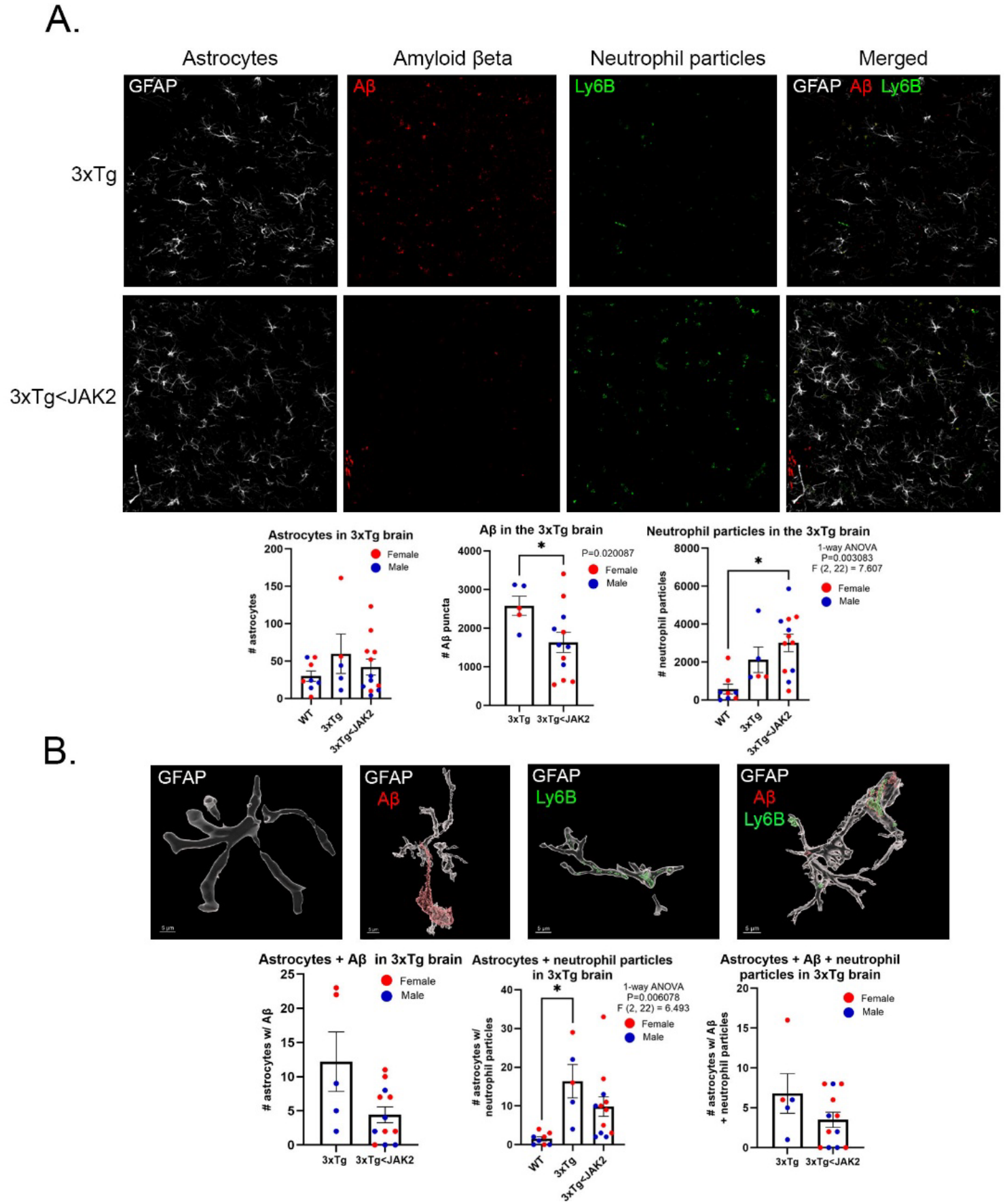
Astrocytes internalization of disease associated proteins. **A.** Representative confocal micrographs and quantification of astrocytes, Aβ, and neutrophil particles (Ly6B) in 3xTg and 3xTg<JAK2^+nt^ mice at 15 months of age. **B.** Example of IMARIS 3D reconstruction of astrocytes with and without protein internalization in the 3xTg mouse. Quantification of astrocytes with Aβ with or without neutrophil particles. Data represent group means ± SEM. Individual data points shown by sex (males= blue, females= pink). *p < 0.05.

Neutrophil extracellular vesicles are internalized by various cells^37^. This internalization was shown to change cellular activation and phenotype. As such, here we used morphological assessment to characterize the effect of Aβ, neutrophil particles (with and without JAK2 activation), and p-tau internalization on astrocyte morphology.

Morphological assessment of neutrophils showed higher complexity in those isolated from female 3xTg<JAK2^+nt^ mice than those from 3xTg or male 3xTg<JAK2^+nt^ mice at 15 months of age (Figure 6A). As noted, no astrocytes were found with only Aβ in male 3xTg<JAK2^+nt^ mice (Supplemental figure 2). Astrocytes with internalized Aβ and Aβ+ neutrophil particles from female 3xTg<JAK2^+nt^ show higher number of branches and process length when compared to male 3xTg<JAK2^+nt^ or 3xTg mice (Figure 6B).

**Figure 6:**
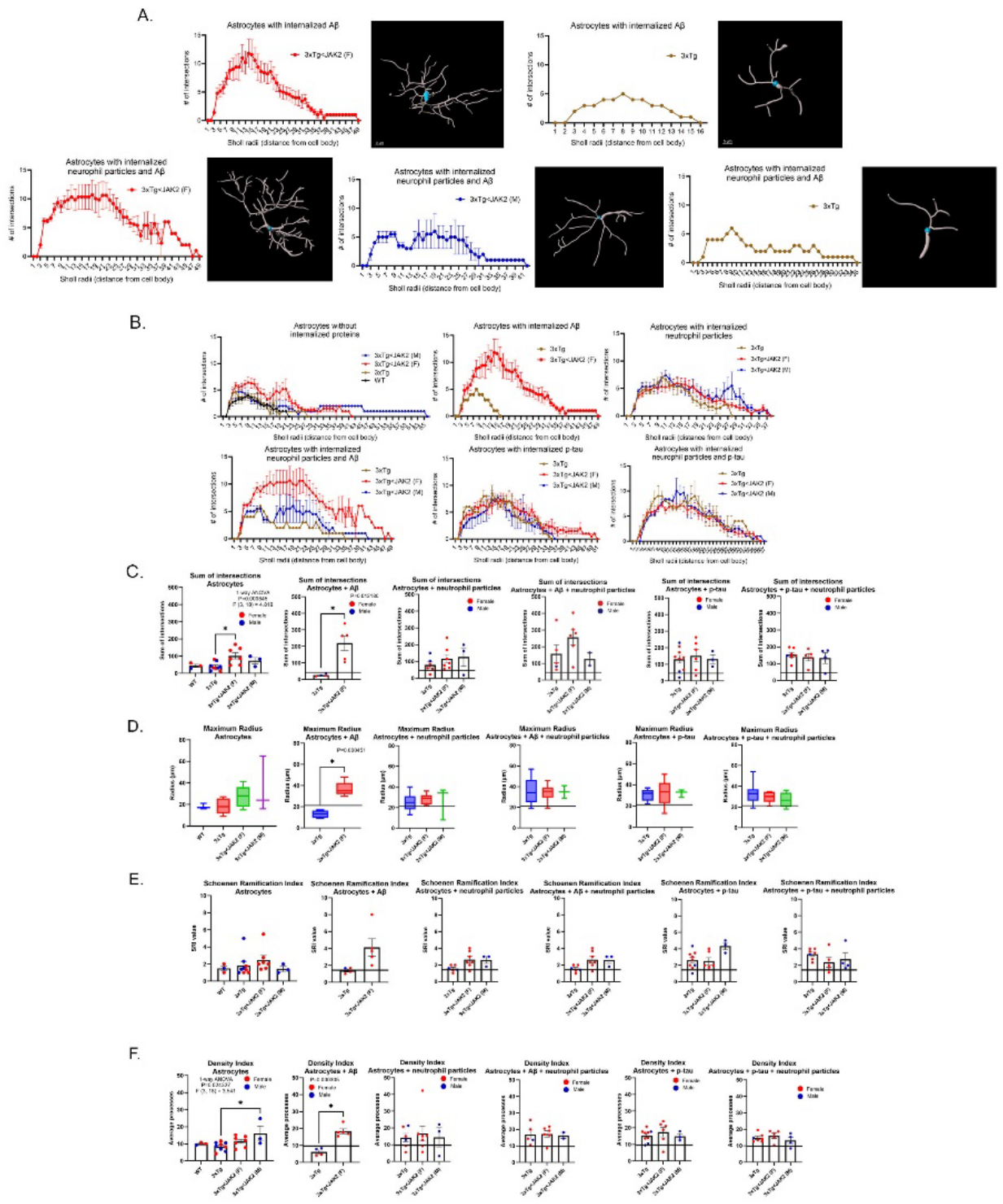
Astrocytes morphological characterization. **A.** Representative IMARIS reconstruction of astrocytes (GFAP labelled). Histogram represents the number of intersections on the Sholl analysis and length of astrocyte processes. **B.** Overlay of histograms of astrocytes with or without internalized proteins. **C.** Quantification of the sum of intersections, **D.** maximum density, **E.** maximum radius, **F.** and density index of astrocytes morphology based on Sholl analysis. Data points shown by sex (males= blue, females= pink). *p < 0.05.

Interestingly, the internalization of neutrophil particles alone or p-tau had no effect on the number of astrocyte branches or process length (Figure 6B). The sum of intersection of astrocyte processes is higher in astrocytes without internalized proteins and those with Aβ alone in female 3xTg<JAK2^+nt^ mice (Figure 6C). Astrocytes with Aβ have a higher branch radius in female 3xTg<JAK2^+nt^ mice when compared to those from 3xTg mice (Figure 6D). No changes were observed in the ramification index (Figure 6E). Interestingly, density index of astrocytes without internalized proteins was only higher in male 3xTg<JAK2^+nt^ when compared to 3xTg (Figure 6F). The density index was also higher in astrocytes with Aβ from female 3xTg<JAK2^+nt^ mice (Figure 6F).

## Discussion

Our findings reveal that targeted modulation of neutrophil JAK2 signaling significantly changes outcomes in the 3xTg-AD mouse model. 3xTg<JAK2^+nt^ mice, which received neutrophils with constitutively active JAK2, showed a striking reversal in sex vulnerability, with female mice showing better survival than males with a change in the start of attrition, opposite to the sex pattern observed in unmanipulated 3xTg mice at 15 months of age. Additionally, 3xTg<JAK2^+nt^ mice also displayed improved spatial working memory, white matter density, and increased oligodendrocyte and axon density. These data suggest that neutrophil activity may exert stage or age specific effects on disease progression in the 3xTg mouse model of AD

A recent publication showed that mortality rate in the 3xTg mouse changes with age^38^. Like ours, their study showed that attrition starts in the 3xTg female mice at 5 months of age and males 12 months of age. Although female mice showed higher mortality early, at 15 months of age, there is a shift in sex vulnerability with loss of males surpassing that of the females^38^. This led to a final loss of 80 percent male 3xTg mice and 50% females at 20 months of age^38^. These data show that survival is a critical outcome in this mouse model. Our data suggest that neutrophil activity may play a critical role in this process. Indeed, activating JAK2 in neutrophils was sufficient in increasing survival in female mice and decreasing survival in male mice before 15 months of age.

A correlation has been observed between the loss of myelination and cognitive decline in AD^39^. In a recent study, increasing myelination improved the performance of APP/PS1 mice in cognitive tasks^40^. Our data suggest that loss of myelin, and potential vulnerability od oligodendroglia, is due to the inflammation associated with AD. Indeed, modulating inflammation through neutrophil JAK2 signaling led to increased myelin density and the density of oligodendroglia in the surviving 3xTg<JAK2^+nt^ mice at 15 months of age. Various subsets of neutrophils have been shown to release neurotrophic growth factors^41^. Therefore, we postulate that the activation of JAK2 in neutrophils may lead to the release of neurotrophic and oligotrophic factors in the 3xTg mice. In addition, we propose that the improvement in axons density in the 3xTg<JAK2^+nt^ mouse is a function of improved myelination. It is however possible that the activation of JAK2 in neutrophils early in disease preserved the density of myelin and oligodendroglia in the 3xTg mouse.

Neutrophil infiltration in AD has long been viewed as detrimental^12–14,42^. Our data suggests a more nuanced narrative. Our lab previously showed a deficit in neutrophils isolated from the 3xTg mouse^10^, a deficit demonstrated in AD patients^11^. This study shows that modulating neutrophil function is beneficial in a sex dependent manner. There is an inherent sex bias in neutrophil function and activity^43–45^. Therefore, these data suggest that this sex bias and deficit in function greatly influence the role of neutrophils in AD pathology. These data show that neutrophil may be a therapeutic target in AD.

## Conclusion

In conclusion, this work reveals that the JAK2 signaling in neutrophils plays an important role in AD pathology. Constitutive JAK2 activation in neutrophils promoted survival in female while impairing it in male 3xTg mice. At 15 months of age, Constitutive JAK2 activation in neutrophils led to cognitive improvement, recovery of white matter, and increased oligodendroglia. These effects are likely mediated by distinct molecular mechanisms that remain to be elucidated. Together, these findings demonstrate that modulating neutrophil signaling, rather than globally depletion, is a potential therapeutic approach to affecting change at specific stages of AD.

## Acknowledgements

We extend our sincere thanks to the staff of the Advanced Modeling and Imaging Facility (AMIF), Microscopy Core, and the Rodent Behavioral Core at WVU for all of the help throughout this project.

## Supplemental materials

**Supplemental figure 1:**
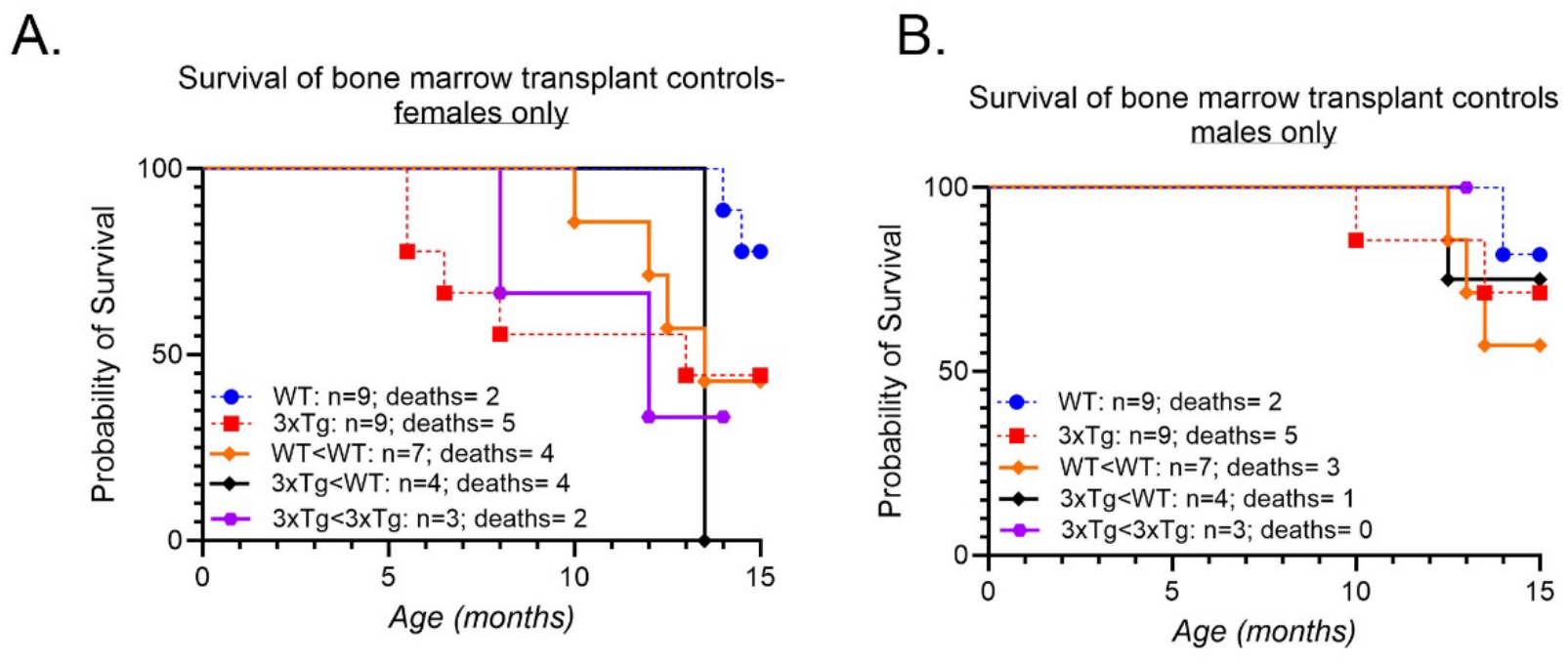
Bone marrow transplant controls **A.** Kaplan-Meier curves of survival probability in female control mice. **B.** Kaplan-Meier curves of survival probability in male control mice.

**Supplemental figure 2:**
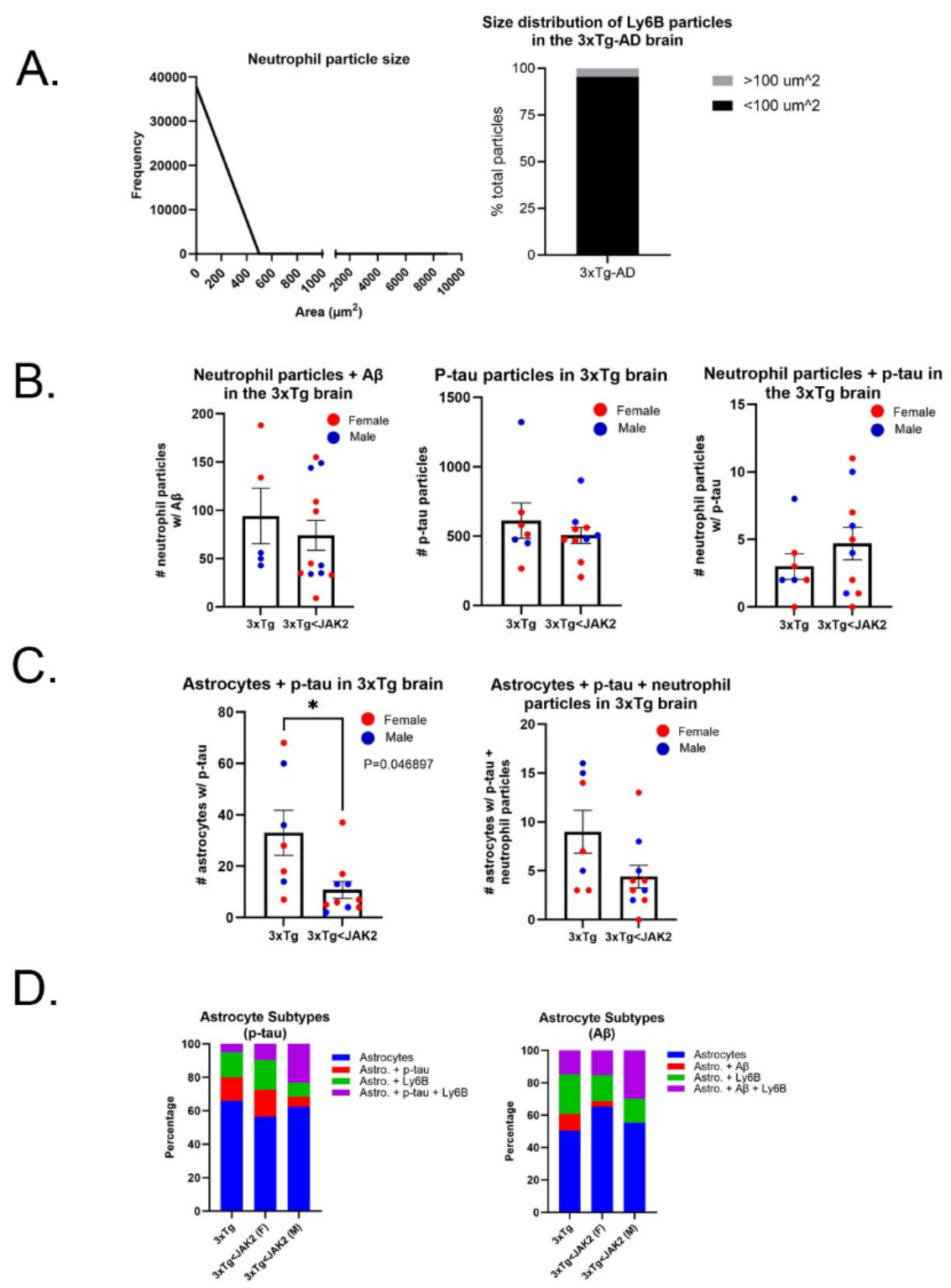
Neutrophil particles and astrocyte populations in 3xTg and 3xTg<JAK2^+nt^ mice. **A.** Distribution of neutrophil particles (Ly6B) in the brain. **B.** Graphs represent the number of neutrophil particle and its association with Aβ and ptau. **C.** Number of astrocytes with internalized p-tau and ptau+ neutrophil particles in brain. **D.** Proportion of astrocytes with various internalized proteins in the brain of WT, 3xTg, and 3xTg<JAK2^+nt^ mice. Data points shown by sex (males= blue, females= pink). *p < 0.05.

